# Pan4NGS: A pangenome-guided framework for germline and somatic variant analysis from short-read whole-genome sequencing

**DOI:** 10.64898/2026.12.21.775863

**Authors:** Yu Chai, Xia Tang, Ziyi Yang, Songyang Li, Weishun Zeng, Yan Lu, Shuhua Xu, Chinese Pangenome Consortium (CPC)

**Affiliations:** State Key Laboratory of Genetic and Development of Complex Phenotypes, Center for Evolutionary Biology, School of Life Sciences, Fudan University, Shanghai 200438, China; Human Phenome Institute, Zhangjiang Fudan International Innovation Center, Fudan University, Shanghai 201203, China; Ministry of Education Key Laboratory of Contemporary Anthropology, Fudan University, Shanghai 201203, China; Vienna Centre for Advanced Studies (ViCAS), University of Vienna, Vienna 1010, Austria

## Abstract

Linear reference genomes incompletely represent human genetic diversity, introducing reference bias and limiting variant detection from short-read sequencing data. Pangenome graphs address this limitation by incorporating alternative haplotypes, but their routine use requires accessible, reproducible workflows. Here, we present Pan4NGS, a Nextflow-based pipeline for population-scale analysis of human short-read whole-genome sequencing data using near-telomere-to-telomere pangenome references. Pan4NGS constructs a personalized graph for each sample through read-informed haplotype sampling, then combines graph-based alignment and deep learning–based small-variant calling with alignment-free genotyping of structural variants represented in a sample-specific panel. The pipeline accepts FASTQ, BAM or CRAM files, supporting both newly sequenced genomes and reanalysis of existing cohorts. Additional modules detect structural and copy number variants, genotype tandem repeats and identify candidate somatic variants. Benchmarking on the Genome in a Bottle sample HG002 at 30× coverage yielded F1 scores of 99.21% for single-nucleotide variants and 96.28% for short insertions and deletions, with 25% and 13% fewer errors, respectively, than BWA-MEM with DeepVariant. For structural variant event detection, PanGenie with the Chinese Pangenome Consortium phase II (CPC2) core panel achieved a mean F1 score of 74.8%, compared with 53.6% for GraphTyper2, although reference assemblies, panels and sequencing runs differed among workflows. With its modular architecture and standardized execution, Pan4NGS provides a practical framework for integrating pangenome references into large-scale human genetic studies.

## Introduction

The linear reference genome laid the foundation for human genetic research, but reliance on a single reference sequence limits the representation of human genetic diversity. A major consequence is reference bias: reads containing sequences that diverge from the reference may align incorrectly or fail to align, resulting in missed variants and false-positive calls.^1,2^ These effects are particularly relevant when analyzing individuals and populations whose genetic variation is poorly represented by the reference.

Pangenome graphs offer an alternative by incorporating sequences from multiple individuals into a shared reference framework.^3,4^ Built from high-quality genome assemblies generated using long-read sequencing, these graphs represent genetic variation as alternative paths rather than as differences from a single sequence. In reference-guided approaches, divergent sequences are integrated into a graph anchored to a backbone assembly, providing additional alignment paths for reads carrying non-reference alleles.^5,6^ Pangenome references representing globally diverse and region-specific populations have demonstrated the value of this approach for capturing variation, particularly structural variants (SVs), that is incompletely characterized by conventional linear-reference analyses.^7,8^

Despite advances in long-read sequencing, short-read sequencing remains widely used in human genomics because of its relatively low cost, high base accuracy and extensive availability in existing cohorts. Methods for graph-based read alignment, personalized pangenome references and haplotype-based genotyping now make it possible to use pangenome resources to improve variant detection from short reads.^9–11^ Translating these methodological advances into routine population-scale analyses, however, requires an integrated, reproducible workflow that connects reference preparation, read processing, variant calling and quality control.

Here, we describe Pan4NGS, a pipeline for analyzing paired-end short-read whole-genome sequencing (WGS) data using a pangenome graph as the reference. Pan4NGS combines sample-specific graph personalization with small-variant calling and panel-based SV genotyping, providing a workflow from sequencing reads to variant calls. The pipeline accepts FASTQ, BAM or CRAM files, supporting both newly sequenced genomes and reanalysis of existing cohorts. This protocol details workflow setup, execution, output validation and benchmarking to facilitate the adoption of pangenome-guided analysis in human genetic studies. The workflow also supports SV discovery, copy number analysis and tandem repeat genotyping, as well as tumor-only detection of candidate somatic small variants and SVs.

### Development of the protocol

To refine variant calling from short reads by reducing the mapping bias introduced by a single linear reference, we integrated established pangenome methods into a Nextflow^12^ pipeline. The fundamental change from conventional analysis is the reference, a pangenome graph constructed with Minigraph-Cactus.^6^ Divergent sequences appear as bubbles relative to the backbone assembly, so variants can still be reported in conventional chromosomal coordinates. We developed the pipeline alongside phase II of the Chinese Pangenome Consortium (CPC2; S.L. et al., manuscript under review) and use its near-telomere-to-telomere graphs, built on T2T-CHM13v2.0 (hereafter CHM13v2),^13,14^ in the germline examples.

The pipeline has three main parts (Fig. 1). First, it selects the graph haplotypes that best match the k-mer content of the reads from each sample, producing a personalized graph.^10^ Second, for small variants, vg Giraffe^9^ aligns the reads to the personalized graph. The alignments are projected onto the linear reference and locally realigned. DeepVariant^15^ then calls single-nucleotide variants (SNVs) and short insertions and deletions (indels), including alleles absent from the graph. Third, for SVs, PanGenie^11^ genotypes the alleles in a phased panel derived from the personalized graph, using k-mers in the reads without read alignment.

**Fig. 1.**
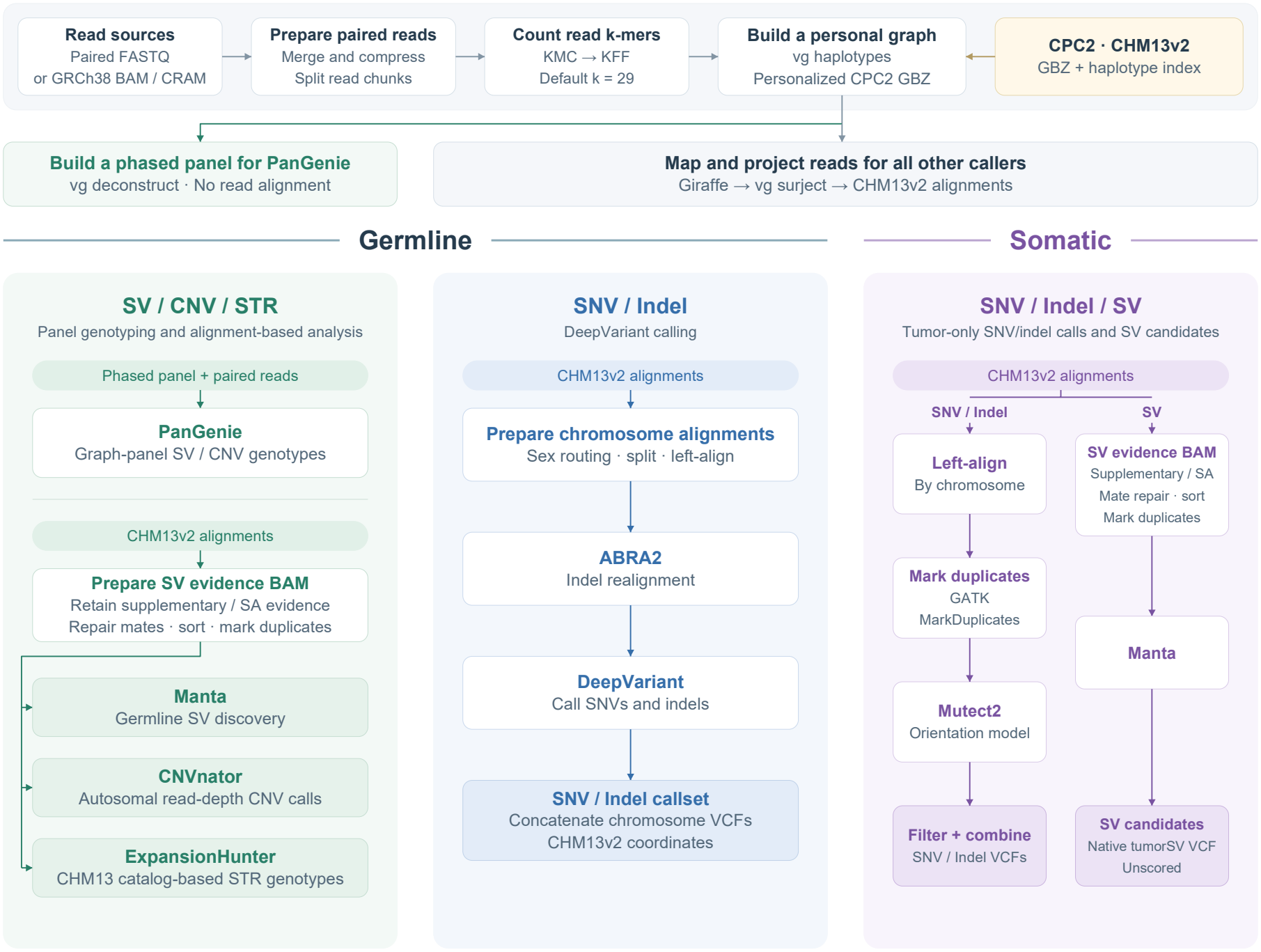
Pan4NGS workflow for paired-end short reads. Each branch prepares reads from FASTQ, BAM or CRAM files and uses 29-mer counts to sample haplotypes from the pangenome graph. For alignment-based analyses, vg Giraffe maps reads to the personalized graph and vg surject projects the alignments onto CHM13v2. The germline small-variant branch (blue) realigns reads by chromosome. DeepVariant calls SNVs and indels using the specified ploidy for chrX and chrY. The SV genotyping branch (green) converts the personalized graph into a phased panel. PanGenie genotypes panel alleles directly from the reads. The other green branches use Manta, CNVnator and ExpansionHunter. The purple branches use Mutect2 and Manta in tumor-only mode. Installation and sample sheet preparation (Steps 1–7) precede all branches. Step numbers refer to the Procedure.

In addition to panel genotyping, Pan4NGS uses Manta to discover SVs from read alignments, CNVnator to detect autosomal copy number changes and ExpansionHunter to genotype tandem repeats at specified loci. In tumor-only mode, Mutect2 calls candidate somatic SNVs and indels, and Manta reports unscored SV candidates.

Pan4NGS v0.3.0 checks the inputs before submitting tasks, records reference and container checksums and reports which chromosomes contributed to the final small-variant call set.

### Overview of the procedure

Install the workflow and validate the resources (Steps 1–4), then prepare a sample sheet (Steps 5–7). Launch the small-variant branch, which prepares the reads, counts k-mers and samples graph haplotypes (Steps 8–11), then maps the reads and calls variants (Steps 12–15). Launch the SV genotyping branch in a separate Nextflow run (Steps 16–20, Fig. 1). This run repeats read preparation and haplotype sampling but skips the mapping indexes, read alignment and sex-chromosome ploidy assignment. For the optional analyses, proceed from Step 7 to the commands after Step 20. Check the output files, archive the run records and benchmark a representative sample (Steps 21–24).

### Applications

Pan4NGS can process newly sequenced genomes or reanalyze cohorts for which only BAM or CRAM files are available. In the latter case, the workflow recovers paired reads from the alignments. The small-variant branch remaps these reads to the graph, avoiding coordinate conversion of existing calls. The SV genotyping branch returns genotypes for all variant classes in the sample-specific panel. Users can extract an SV subset by specifying the event types and sizes of interest. Manta can also detect events absent from the panel. Tumor-only calls require independent confirmation of somatic origin.

### Comparison with other methods

We compared Pan4NGS with two workflows that use BWA-MEM^16^ to align reads to CHM13v2 and either GATK HaplotypeCaller^17^ or DeepVariant^15^ to call small variants. At 30× coverage of HG002, Pan4NGS yielded 25% fewer SNV errors and 13% fewer indel errors than BWA-MEM with DeepVariant. Relative to BWA-MEM with GATK HaplotypeCaller, the reductions were 63% and 47%, respectively (Fig. 2 and Table 1). The workflows also differed in duplicate marking, realignment and sex-chromosome ploidy, so the comparison cannot isolate the effect of graph alignment. Graph personalization and indexing add computational cost.

**Fig. 2.**
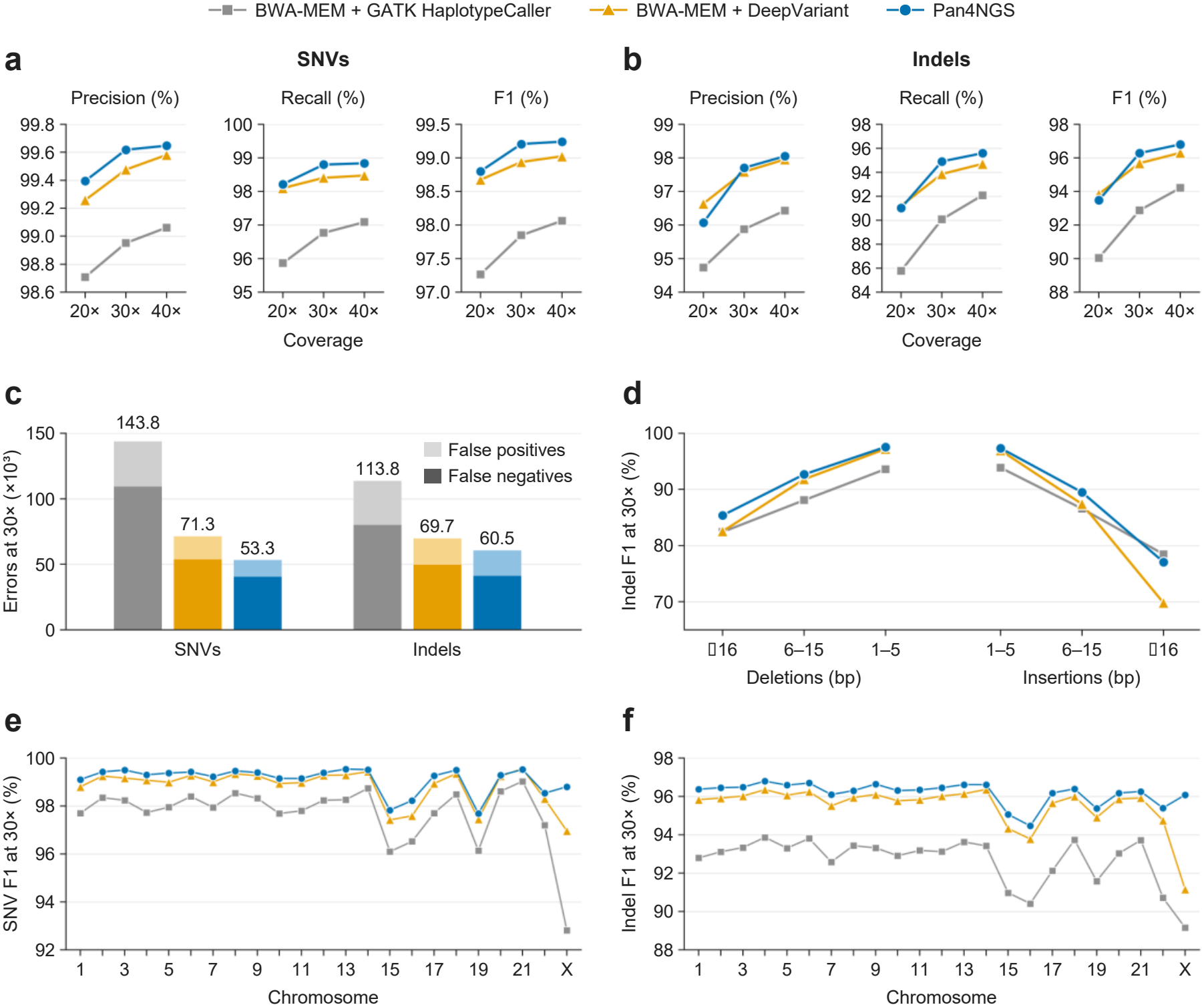
Small-variant accuracy in HG002. **a,b,** Precision, recall and F1 scores for SNVs (**a**) and indels (**b**) at 20×, 30× and 40× coverage. Gray squares, BWA-MEM with GATK HaplotypeCaller. Orange triangles, BWA-MEM with DeepVariant. Blue circles, Pan4NGS. **c,** False negatives (dark) and false positives (light) at 30×. Labels show total errors in thousands. **d,** Indel F1 scores by variant size and type at 30×. **e,f,** Chromosome-specific F1 scores for SNVs (**e**) and indels (**f**) at 30×. Panels **a**–**d** include chr1–chr22, chrX and chrY. Panels **e** and **f** omit chrY, which contained only 119 benchmark SNVs and 234 benchmark indels. We used the same reads and CHM13v2 reference for each workflow and evaluated PASS calls with hap.py and vcfeval in GIAB v5.0q benchmark regions. The linear workflows treated both sex chromosomes as diploid. Each workflow was run once per coverage level. Source data are provided.

**Table 1.** Small-variant accuracy for HG002 on T2T-CHM13v2.0.

| **Depth** | **Workflow** | **SNV precision** | **SNV recall** | **SNV F1** | **Indel precision** | **Indel recall** | **Indel F1** |
|---|---|---|---|---|---|---|---|
| 20× | BWA-MEM + HC | 98.71 | 95.86 | 97.26 | 94.73 | 85.78 | 90.03 |
| 20× | BWA-MEM + DeepVariant | 99.26 | 98.10 | 98.67 | 96.64 | 91.21 | 93.84 |
| 20× | Pan4NGS | 99.39 | 98.21 | 98.80 | 96.07 | 91.02 | 93.48 |
| 30× | BWA-MEM + HC | 98.95 | 96.77 | 97.85 | 95.87 | 90.07 | 92.88 |
| 30× | BWA-MEM + DeepVariant | 99.48 | 98.41 | 98.94 | 97.59 | 93.85 | 95.68 |
| 30× | Pan4NGS | 99.62 | 98.80 | 99.21 | 97.70 | 94.91 | 96.28 |
| 40× | BWA-MEM + HC | 99.06 | 97.08 | 98.06 | 96.43 | 92.08 | 94.21 |
| 40× | BWA-MEM + DeepVariant | 99.58 | 98.47 | 99.02 | 97.95 | 94.70 | 96.30 |
| 40× | Pan4NGS | 99.65 | 98.84 | 99.24 | 98.05 | 95.59 | 96.81 |

We evaluated PASS calls with hap.py v0.3.15 and vcfeval, pooling counts over chr1–chr22, chrX and chrY within GIAB v5.0q benchmark regions. Each workflow was run once at each coverage. HC, GATK HaplotypeCaller. All metrics are percentages.

Manta^18^ discovers SVs from read alignments. GraphTyper2 and PanGenie genotype prespecified alleles.^11,19^ We compared PanGenie on CHM13v2 with GraphTyper2 on GRCh38 (Fig. 3a,b). PanGenie used the CPC2 core panel and GraphTyper2 used the YangLab 1000 Chinese Pangenome (1KCP) panel.^20^ In a separate analysis of copy number variants (CNVs), we compared PanGenie, again using the CPC2 core panel, with CNVpytor,^21^ DELLY^22^ and DRAGEN CNV (Fig. 3c–e). We assessed recovery of benchmark events without evaluating absolute copy number.

**Fig. 3.**
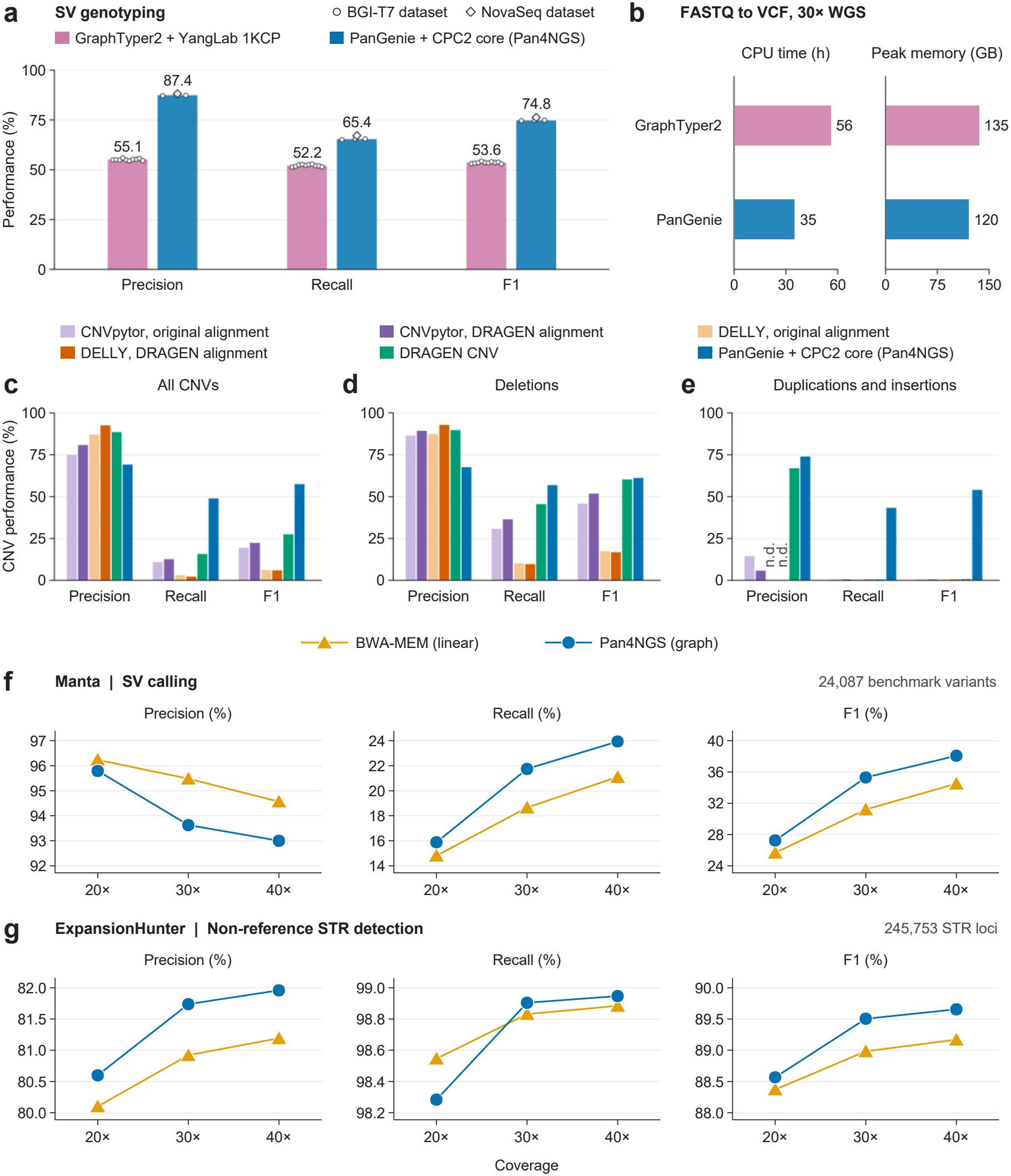
Structural variants, copy number variants and short tandem repeats in HG002. **a,** Precision, recall and F1 scores at approximately 30× coverage, evaluated against the GIAB v5.0q SV benchmark for GRCh38. Bars and numbers show means across BGI-T7 runs (circles). GraphTyper2 with YangLab 1KCP ran on GRCh38 using ten runs. PanGenie with the CPC2 core panel ran on CHM13v2 and used three other runs. Its calls were lifted over to GRCh38 with pyliftover. All runs were technical replicates of HG002. The diamond represents one NovaSeq data set excluded from the means. **b,** CPU time and peak memory from FASTQ to VCF for one 30× genome per genotyping workflow. **c**–**e,** Performance of CNVpytor and DELLY with the original or DRAGEN alignments, DRAGEN CNV and PanGenie with the CPC2 core panel for all events (**c**), deletions (**d**) and duplications and insertions combined (**e**), evaluated on GRCh38 against events of 10 kb to 10 Mb in the GIAB v5.0q SV benchmark. n.d., undefined because the caller reported no events. **f,g,** Precision, recall and F1 for BWA-MEM (orange triangles) and Pan4NGS (blue circles) on CHM13v2 at nominal coverages of 20×, 30× and 40×. **f,** Manta calls were evaluated against 24,087 benchmark SVs (11,675 deletions and 12,412 insertions). Panels a and f use different reference assemblies and benchmark sets. **g,** ExpansionHunter detection of non-reference repeat lengths at 245,753 short tandem repeat (STR) loci. At 30,477 loci, at least one allele differed from the reference in repeat count. The remaining 215,276 loci were homozygous reference. Missing calls at positive loci counted as missed detections. Source data are provided.

## Experimental design

### Choice of graph and reference

Use a graph, haplotype index and linear reference from the same release. For small-variant calling, we used the Minigraph-Cactus graph cpc2-hprc2-467-mc-chm13.d92.gbz, which incorporates 467 samples from CPC2 and phase II of the Human Pangenome Reference Consortium (HPRC2). Its reference paths begin with CHM13#0#. For the SV genotyping comparison, we used the CPC2 core graph (CPC2.coreRef), which incorporates 234 samples and also uses CHM13v2 as the reference. Record the graph and FASTA checksums, contig names and pseudoautosomal region (PAR) intervals. All variant files and benchmark regions must use the same assembly. Changing contig names alone cannot convert GRCh38 coordinates to CHM13v2.

For CRAM files, use the FASTA with which the reads were encoded to decode them. Use CHM13v2 to report the new calls, regardless of the assembly used to store the original alignments.

### Input data

Retain the pairing and lane order of the reads. If starting from BAM or CRAM files, check whether upstream filtering removed unmapped reads or mates. Read extraction cannot restore discarded sequences. We evaluated paired-end data only.

### Benchmark design and comparators

Benchmark a sample with a truth set for the target assembly before analyzing a cohort. We used PCR-free Illumina NovaSeq reads from HG002 at 20×, 30× and 40× coverage^23^ and the Genome in a Bottle (GIAB) v5.0q benchmarks for CHM13v2, derived from the T2T-HG002 Q100 v1.1 assembly.^24^ The small-variant benchmark spans 2.77 Gb, including 144.6 Mb on chrX and 24.6 Mb on chrY, and contains approximately 3.38 million SNVs and 0.81 million indels. Yi et al. used the November 2024 HG002 draft benchmarks (T2T Q100 v1.1) in their evaluation of PanVariants.^25^ Benchmark regions differ across assemblies and releases. Use the same regions for all workflows in a matched comparison.

We aligned the same reads to CHM13v2 with BWA-MEM v0.7.17 (-M), sorted the alignments with SAMtools^26^ and marked duplicates with GATK v4.2.4.1 MarkDuplicates. We omitted base quality score recalibration because we had no matched set of known variant sites for CHM13v2. We used these alignments as input to DeepVariant v1.10.0 (WGS model) or to GATK HaplotypeCaller in GVCF mode followed by GenotypeGVCFs. Both linear workflows treated chrX and chrY as diploid. Pan4NGS applied a haploid model outside the PARs for HG002.

For the GATK call set, we excluded SNVs with QD < 2.0, QUAL < 30.0, SOR > 3.0, FS > 60.0, MQ < 40.0, MQRankSum < −12.5 or ReadPosRankSum < −8.0. We excluded indels with QD < 2.0, QUAL < 30.0, FS > 200.0 or ReadPosRankSum < −20.0. We evaluated only PASS records from each small-variant workflow.

For the SV genotyping comparison (Fig. 3a), we used BGI-T7 WGS data from HG002 at approximately 30× coverage, generated at Fuwai Hospital, Chinese Academy of Medical Sciences. We ran GraphTyper2 v2.7.7 on GRCh38 using the YangLab 1KCP panel released on 2 December 2025. PanGenie genotyped the CPC2 core panel on CHM13v2, and we lifted its calls over to GRCh38 with pyliftover v0.4.1. We evaluated both call sets against the GIAB v5.0q SV benchmark for GRCh38 (HG002_GRCh38_v5.0q_stvar) with Truvari v4.3.1 and the matching criteria in Step 24B.

For the CNV comparison, PanGenie also used the CPC2 core panel, and we evaluated all call sets on GRCh38. We ran CNVpytor v1.0 with 500-bp bins on chr1–chr22, chrX and chrY, using the -rd, -his, -partition and -call steps in turn, and converted the calls to variant call format (VCF) with cnv2vcf.pl. We retained CNVpytor calls that spanned at least 20 bins (10 kb), had an e-val1 below 1 × 10^−5^, a q0 of at most 0.5 and a pN below 0.1, and lay at least 10 kb from the nearest reference gap. We classified a call as a deletion when its normalized read depth multiplied by (1 + q0) was ≤0.75 and as a duplication when its normalized read depth was ≥1.25. We ran DELLY v1.7.2 and DRAGEN v4.6 with default parameters. The truth set comprised the events of 10 kb to 10 Mb in the GIAB v5.0q SV benchmark for GRCh38. We counted a call as a true positive when it had a reciprocal overlap of at least 50% with a benchmark event of the same class (bedtools intersect -f 0.5 -F 0.5).

For the separate comparisons in Fig. 3f,g, we evaluated BWA-MEM and Pan4NGS alignments of HG002 on CHM13v2 at nominal coverages of 20×, 30× and 40×. Preprocessing differed between workflows, and we could not verify that the read sets were identical. For Manta v1.6.0, we evaluated PASS deletions and insertions of known length ≥50 bp against the GIAB v5.0q draft SV benchmark using Truvari v5.4.0 with wavefront alignment refinement. For ExpansionHunter v5.0.0, we evaluated pure autosomal short tandem repeats (STRs) with 2–6-bp motifs from the Broad Institute’s HG002 assembly-derived development set. We retained loci that mapped reciprocally and uniquely from GRCh38 to CHM13v2 with identical repeat sequences.

For the 500× HapMap Mixture (Fig. 4), we compared archived graph alignments with BWA-MEM alignments to GRCh38. For small variants, we used HPRC phase I alignments projected onto GRCh38 and tumor-only Mutect2 (GATK v4.5.0.0) on chr1–22. We retained PASS calls and calls flagged only with haplotype, clustered_events or both. For SVs, we used full CPC2 graph alignments projected onto CHM13v2 and tumor-only Manta v1.6.0. Of 12,983 reciprocally matched benchmark insertions and deletions, 507 lacked an expected variant allele fraction (VAF) and 47 had discordant VAFs. These comparisons used existing alignments and do not assess the current workflow end to end.

**Fig. 4.**
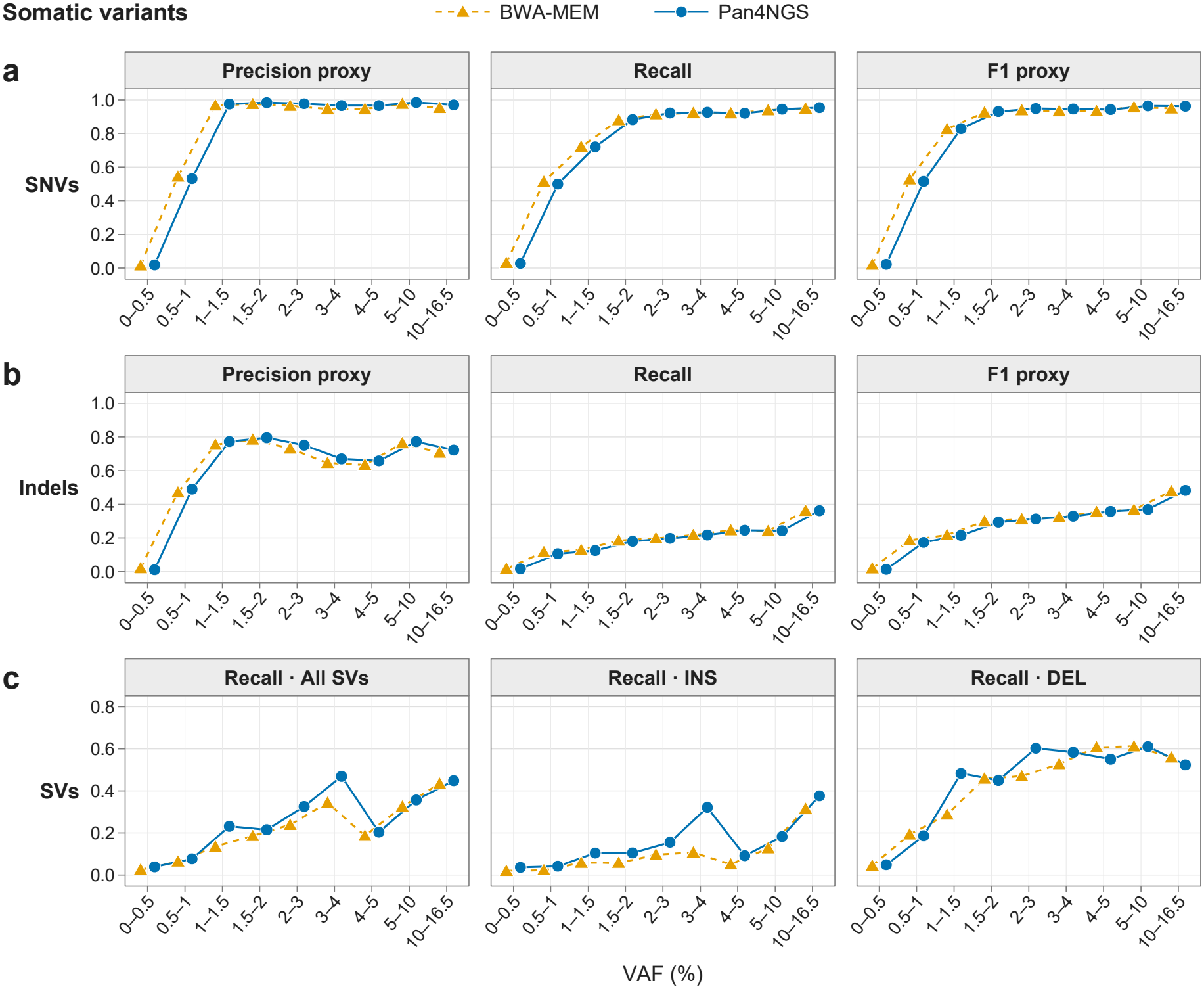
Somatic variant detection across variant allele fractions in the HapMap Mixture. We compared Pan4NGS (blue circles, solid lines) and BWA-MEM (orange triangles, dashed lines) using 500× Illumina whole-genome sequencing data across nine variant allele fraction (VAF) intervals spanning 0–16.5%. Symbols are offset horizontally within each interval for clarity. **a,b,** Mutect2 calls for single-nucleotide variants (SNVs, a) and small insertions and deletions (indels, b). The precision proxy is the fraction of evaluated calls that matched the benchmark, grouped by caller-reported VAF. Recall is the fraction of benchmark alleles detected, grouped by expected VAF. The F1 proxy is the harmonic mean of these two fractions. Precision and F1 are reported as proxies because unmatched calls were not independently adjudicated. **c,** Manta recall by expected VAF for all structural variants (SVs) and separately for insertions (INS) and deletions (DEL). Both workflows were evaluated against 12,429 benchmark variants reciprocally matched between GRCh38 and CHM13v2 with concordant expected VAFs, comprising 8,977 insertions and 3,452 deletions. Only recall is shown because the Manta output lacked call-level VAFs.

### Replication and analysis

HG002 is one biological sample. We ran each small-variant workflow once per coverage level and pooled counts across chromosomes before calculating performance metrics.^27^ For SV genotyping (Fig. 3a), we calculated metrics for each sequencing run and report the arithmetic mean across technical replicates. The sets of runs differed among workflows (see Anticipated results). All comparisons are descriptive.

### Expertise required

Users should be familiar with the Linux command line, Nextflow, Singularity or Apptainer and, for cluster execution, Slurm. Interpreting the results requires experience with BAM, CRAM and VCF files and with variant benchmarking.

### Ethics and data access

We used the HG002 reference sample for benchmarking. For cohort analyses, check that the proposed use of individual-level data is consistent with participant consent, institutional approvals and data access agreements.

### Limitations

PanGenie genotypes only alleles retained in the sample-specific panel. The PanGenie SV branch therefore misses variants absent from the graph or lost during haplotype sampling or panel filtering. For small variants, relative performance varied with coverage. At 20×, the indel F1 score for HG002 was slightly lower with Pan4NGS than with BWA-MEM and DeepVariant (93.48% versus 93.84%, Table 1).

## Materials

## EQUIPMENT

### Hardware

Use a Linux server or cluster with a container runtime and storage accessible to all compute nodes. For small-variant calling, we recommend at least 32 CPU cores and 200 GB of memory per node. Each concurrent mapping task uses approximately 50 GB. Peak memory for the complete SV genotyping branch was 120 GB in the 30× HG002 example (Table 2).

**Table 2.** Computational resources used by Pan4NGS.

| **Directory** | **Process** | **Tasks or chunks** | **CPUs** | **Memory (GB)** | **CPU time (h per task)** |
|---|---|---|---|---|---|
| 110.fastq_prep | PREP | 1 | 8 | <1 | 10–13 |
| 120.kmc | KMC | 1 | 16 | 61 | 2 |
| 130.haplotype | HAP<sup>a</sup> | 1 | 24 | 64 | 1–2 |
| 140.giraffe | MAP | 19 chunks | 8 | 50 | 4 per chunk |
| 150.surject | SURJECT<sup>b</sup> | 1 | 2–16 | 16 | 48 |
| 155.sex_detect | SEX | 1 | 1 | ≤1 | ≤1 |
| Work directory | SPLIT_LEFT | 25 | 4 | ≤1 | ≤1 |
| 170.abra2 | ABRA2<sup>c</sup> | 25 | 8 | 16 | 4–5 |
| 180.dv_autosomes, 181.dv_sex_chr | DV_AUTO, DV_SEX | 25 | 8 | 10 | 8 |
| 182.dv_post_process | POSTPROCESS | 1 | 4 | 16 | – |
| 200.vg_genotype | DECONSTRUCT | 1 | 24 | 99–108 | 1 |
| 210.pangenie | PANGENIE | 1 | 16–24 | ≤120<sup>d</sup> | 17<sup>d</sup> |

All values were measured on a node with AMD EPYC 7662 processors and are rounded. The entries for PREP, KMC, HAP and DECONSTRUCT come from Slurm accounting for three 30× WGS samples sequenced on the BGI-T10 platform and processed from FASTQ files. Elapsed times were 2–3 h for PREP, 11–12 min for KMC, 32–34 min for HAP and 12–19 min for DECONSTRUCT. The 25 chromosome tasks cover chr1–chr22, chrX, chrY and chrM. A dash indicates a value that was not recorded.
<sup>a</sup>HAP included index construction in the measured runs. In the revision used here, the separate INDEX process builds mapping indexes for alignment-based analyses.
<sup>b</sup>The recorded total includes projection, sorting and left alignment. In the germline small-variant workflow used here, SPLIT\_LEFT performs left alignment.
<sup>c</sup>ABRA2 used 8 CPUs, 16 GB and 4 CPU h per chromosome. GATK3 target creation used 1 CPU, 6 GB and up to 1 CPU h.
<sup>d</sup>The 17 CPU h covers DECONSTRUCT and PANGENIE together. The 120-GB peak applies to the entire SV genotyping branch for the 30× HG002 BGI-T7 run with the CPC2 core panel (Fig. 3b).

The 30× HG002 FASTQ files occupy 52.3 GB when compressed. Allow additional space for combined reads, read chunks, graph alignments (GAM), BAM files and the Nextflow work directory. Measure peak storage use in a pilot run before scheduling a cohort.

### Software

- Nextflow ≥24.10.0^12^ (https://www.nextflow.io)
- Java ≥17 (https://openjdk.org), Python ≥3.9 (https://www.python.org) and Bash (https://www.gnu.org/software/bash/)
- Singularity (https://docs.sylabs.io) or Apptainer (https://apptainer.org)
- GNU coreutils for split (https://www.gnu.org/software/coreutils/), gzip (https://www.gnu.org/software/gzip/) and pigz v2.8 (https://zlib.net/pigz/)
- Pan4NGS v0.3.0 (https://github.com/Shuhua-Group/Pan4NGS). See Code availability for the exact revision.
- vg v1.74.1 for haplotype sampling and graph alignment^9,10^ (https://github.com/vgteam/vg)
- KMC v3.2.4^28^ (https://github.com/refresh-bio/KMC)
- SAMtools v1.17 and BCFtools v1.17 with HTSlib, bgzip and tabix^26,29^ (https://www.htslib.org)
- FreeBayes v1.3.6^30^ for bamleftalign (https://github.com/freebayes/freebayes)
- GATK v3.8-1^17^ for RealignerTargetCreator (https://github.com/broadgsa/gatk)
- BEDTools v2.31.0^31^ (https://github.com/arq5x/bedtools2)
- ABRA2 v2.24^32^ (https://github.com/mozack/abra2)
- DeepVariant v1.10.0 with the WGS model^15^ (https://github.com/google/deepvariant)
- PanGenie v4.2.1^11^ (https://github.com/eblerjana/PanGenie)
- Picard v3.4.0-12-gfc0b08410-SNAPSHOT (https://broadinstitute.github.io/picard/)
- pysam v0.23.3 for the bundled tests (requirements-test.txt)
- For optional analyses, use Manta v1.6.0, CNVnator v0.4.1 with ROOT, ExpansionHunter v5.0.0 or GATK 4 (Mutect2), as appropriate. Optional software for benchmarking and method comparisons
- hap.py v0.3.15^27^ (https://github.com/Illumina/hap.py) with vcfeval^33^ from RTG Tools v3.12.1 (https://github.com/RealTimeGenomics/rtg-tools)
- Truvari v4.3.1^34^ for Step 24B and v5.4.0 for Fig. 3f (https://github.com/ACEnglish/truvari)
- pyliftover v0.4.1 (https://github.com/konstantint/pyliftover) for converting CHM13v2 SV calls to GRCh38 coordinates in Fig. 3a
- BWA v0.7.17^16^ (https://github.com/lh3/bwa) and GATK v4.2.4.1^17^ (https://github.com/broadinstitute/gatk) for the linear workflows
- Manta v1.6.0^18^ (https://github.com/Illumina/manta), GraphTyper2 v2.7.7^19^ (https://github.com/DecodeGenetics/graphtyper), CNVpytor v1.0^21^ (https://github.com/abyzovlab/CNVpytor), DELLY v1.7.2^22^ (https://github.com/dellytools/delly) and DRAGEN v4.6 (Illumina) for the SV and CNV comparisons

**▴ CRITICAL** Record the checksum of each container image in the resource lock (Step 2). Images with the same version label can differ in content.

### Input data and reference resources

- HG002 (NA24385) PCR-free NovaSeq WGS reads (2 × 151 bp) at 20×, 30× and 40× coverage from the Google Brain Genomics Sequencing Dataset for Benchmarking and Development.^23^ At https://s3.amazonaws.com/genomics-benchmark-datasets/google-brain/fastq/novaseq/wgs_pcr_free/ use the path
- <DEPTH>/HG002.novaseq.pcr-free.
- <DEPTH>.R1.fastq.gz and the corresponding R2 file. Replace
- <DEPTH> in both positions with 20x, 30x or 40x.
- GIAB HG002 v5.0q small-variant benchmark^24^ for CHM13v2 (HG002_CHM13v2.0_v5.0q_smvar.vcf.gz and HG002_CHM13v2.0_v5.0q_smvar.benchmark.bed), with the VCF index
- GIAB HG002 v5.0q SV benchmark^24^ for CHM13v2 (HG002_CHM13v2.0_v5.0q_stvar.vcf.gz and HG002_CHM13v2.0_v5.0q_stvar.benchmark.bed), with the VCF index
- GIAB HG002 v5.0q SV benchmark^24^ for GRCh38 (HG002_GRCh38_v5.0q_stvar.vcf.gz and HG002_GRCh38_v5.0q_stvar.benchmark.bed), with the VCF index, for the SV genotyping comparison (Fig. 3a)
- T2T-CHM13v2.0 reference FASTA^13,14^ (https://github.com/marbl/CHM13) and PAR intervals in BED format for the same assembly
- CPC2–HPRC2 graph (467 samples) and matching .hapl index (https://pog.fudan.edu.cn/cpc/#/data). The MD5 checksum of the GBZ file used here is f490704412c649581c5ce1521b69467d.
- CPC2 core graph (CPC2.coreRef, 234 samples) and matching .hapl index from the same portal, for the SV genotyping comparison (Fig. 3a)
- HG002 BGI-T7 WGS reads at approximately 30× coverage for the SV genotyping comparison (Fig. 3a), generated at Fuwai Hospital, Chinese Academy of Medical Sciences
- YangLab 1KCP panel^20^ released on 2 December 2025 (https://yanglab.westlake.edu.cn/1kcp) for the GraphTyper2 comparison

**! CAUTION** Obtain the required permissions before accessing individual-level sequencing data.

## EQUIPMENT SETUP

### Software environment

Install Nextflow, Java, Python, Bash, gzip, GNU split and pigz on the Linux host that will launch the workflow. Prepare Singularity or Apptainer images for the entries in the images section of the resource template (samtools, pigz, vg, kmc, freebayes, gatk3, bedtools, abra2, deepvariant, bcftools and pangenie). Check that the container runtime is available on each compute node.

### Computing resources

Set the CPU and memory requests per task with --process_cpus and --process_memory. The local and slurm profiles request 24 CPUs and 160 GB per task by default. Each process can run up to four tasks concurrently (maxForks = 4), and the slurm profile can submit up to 32 jobs at once. Set the partition, account, time limits and concurrency in a site configuration file. Pass the file with -c site.config. Use withName selectors to adjust requests for individual processes (Table 2).

**▴ CRITICAL** Set kmc_ram in resources.json to at most 80% of the memory requested for KMC. The default value of 64 GB requires at least 80 GB of task memory. GATK3 uses a 6-GB Java heap, and pigz uses up to four threads for chunk compression. PanGenie-index and PanGenie use the allocated CPU count.

### Reference bundle

Prepare the reference FASTA (ref), a FASTA with simplified headers if needed (ref_clean), their indexes, a sequence dictionary, the GBZ graph, its haplotype index and the PAR BED file. Set path_prefix to the reference path prefix in the graph.

bamleftalign, GATK3 RealignerTargetCreator and PanGenie-index use ref. ABRA2 and DeepVariant use ref_clean. If header descriptions need editing, retain the same contig identifiers, sequences and coordinates. We used one FASTA for both settings. For CRAM input, also supply the indexed decoding FASTA. Keep the reference files read-only and archive a manifest with each run.

## Procedure

### Install Pan4NGS and check resources ● TIMING 1–2 h, excluding downloads

**1** Clone the repository and check out the revision used here (release v0.3.0). Record the full commit identifier and the checksum of the source archive.

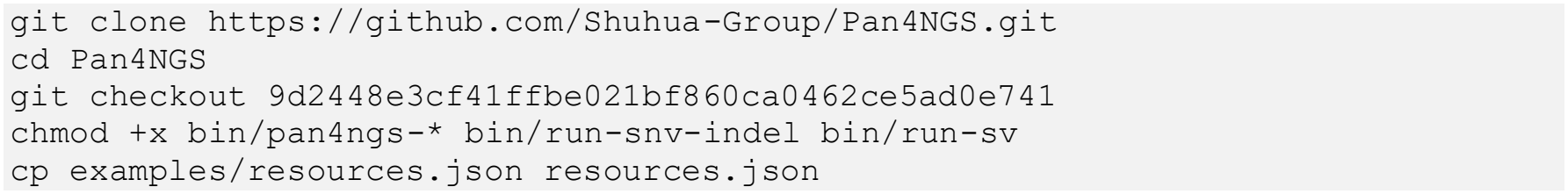

**2** Replace the example paths in resources.json with absolute paths. For CRAM input, copy examples/resources.bam_cram.json to resources.json first. Set the container runtime (runtime), mounted directories (bind) and image paths (images). Set ref, graph_gbz, graph_hapl, path_prefix, chromosomes, reads_per_chunk, kmer_length, kmc_ram and exclude_graph_sample for both branches. For small-variant calling, also set ref_clean, par_bed, autosomes and expansion_bases. Set input_cram_ref to the encoding FASTA for CRAM files and to null for FASTQ or BAM files.

Check the JSON syntax and run the preflight check to record SHA-256 checksums of the references and images. For the SV genotyping branch, set --variant-type to sv.

Keep a separate lock file for each branch.

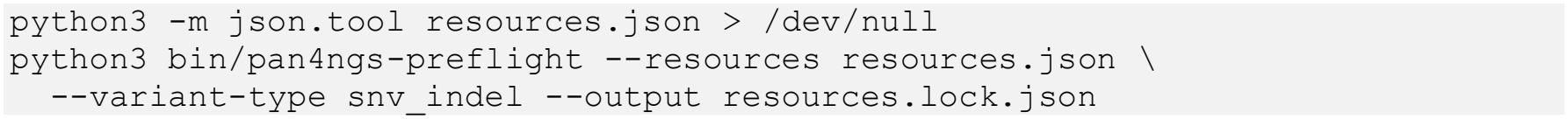

**▴ CRITICAL STEP** Run preflight separately to record checksums. At launch, Nextflow checks the configuration and file paths. It rejects missing resources, nonpositive values for reads_per_chunk, kmer_length or kmc_ram and duplicate chromosome names. For small-variant calling, include chrX and the configured autosomes. The preflight check inspects contigs and PAR intervals. Verify graph and reference compatibility separately (Table 3).

**Table 3.** Troubleshooting Pan4NGS.

| **Step** | **Problem** | **Possible reason** | **Solution** |
|---|---|---|---|
| 2, 4, 8, 9, 16 | The workflow stops before submitting tasks | A required setting, input file or image is missing or inaccessible | Correct the paths in resources.json. Confirm access from the launch and compute nodes, then repeat Step 2 for the selected branch. |
| 2, 6, 9, 16 | CRAM decoding fails or yields too few reads | The decoding FASTA is incorrect or lacks an index. Input directories are inaccessible, or reads were removed upstream. | Check input_cram_ref against the encoding reference and verify the .fai file. Add the input and FASTA directories to bind. Use the original FASTQ files if reads were discarded. |
| 8, 9, 16 | KMC rejects the memory setting | kmc_ram exceeds 80% of the task memory | Lower kmc_ram or increase --process_memory. For kmc_ram of 64 GB, request at least 80 GB. |
| 11, 12 | Sampling, mapping or projection fails | The graph, haplotype index, path prefix or reference files do not match | Use the matched GBZ and .hapl files. Compare vg paths output with path_prefix and the chromosome list. Check that ref and ref_clean agree in sequence and contig names. |
| 13 | The run reports “Cannot infer sex” | No reads map to chrX or a required count is unavailable | Inspect the BAM header, read counts and task log. Resolve missing contigs or inadequate coverage before applying a sample sheet override. |
| 12–15 | A chromosome has no reads or the final set is incomplete | The chromosome names differ, a task failed or an expected chromosome has no coverage | Check mapped reads by contig, the graph paths and the BAM header. Correct the configuration or failed task. After resuming, inspect the completeness report. |
| 13, 15 | chrY is absent or the apparent ploidy is unexpected | The applied setting or PAR intervals are incorrect, or haploid calls appear homozygous | Check the applied label, read ratio and PAR BED. The female setting omits chrY. With the male setting, 1/1 can represent a haploid alternate call outside a PAR. |
| 17–19 | Panel construction fails or PanGenie produces an empty VCF | Filtering removed all alleles, the panel is invalid, input files are inaccessible or memory ran out | Check the panel report and task log. Inspect allele representation, record order and phasing. Verify both FASTQ mounts and review peak memory before changing the request. |
| 8, 9, 16 | Jobs remain pending or terminate early | Requests exceed partition limits or local tasks exhaust available memory | Review scheduler logs. Adjust CPU and memory requests with withName selectors or reduce maxForks. Compare the revised limits with the pilot trace. |
| 24A | Recall is low across chromosomes, or sex-chromosome evaluation fails | The sample, assembly, intervals or ploidy settings differ | Check the sample identifiers, FASTA, VCFs and BED. Use the same chromosome in the BED and -l argument. For HG002, specify --gender male. |
| 24A, 24B | Summary metrics disagree | A summary includes overlapping strata, mixes truth and query counts or averages the wrong units | Select one aggregate row per chromosome and type. Sum counts before calculating genome-wide metrics. Compute SV metrics within runs before averaging across runs. |

**? TROUBLESHOOTING**

**3** Check that each FASTA has a .fai index. For small-variant calling, supply a sequence dictionary with the same stem as ref (for example, chm13v2.0.dict for chm13v2.0.fa). For the example data, use 20 million read pairs per chunk, a k-mer length of 29, 64 GB for KMC and a 160-bp extension of each realignment target. The exclude_graph_sample setting removes a named sample (GRCh38 by default) from the SV panel. The reference paths determine the output coordinates.

**4** Check that the containers can read the input and reference files through the configured mounts. Verify that the GATK3 image contains /usr/GenomeAnalysisTK.jar and that /opt/deepvariant/bin/run_deepvariant supports --haploid_contigs and --par_regions_bed. Optionally, run the bundled tests.

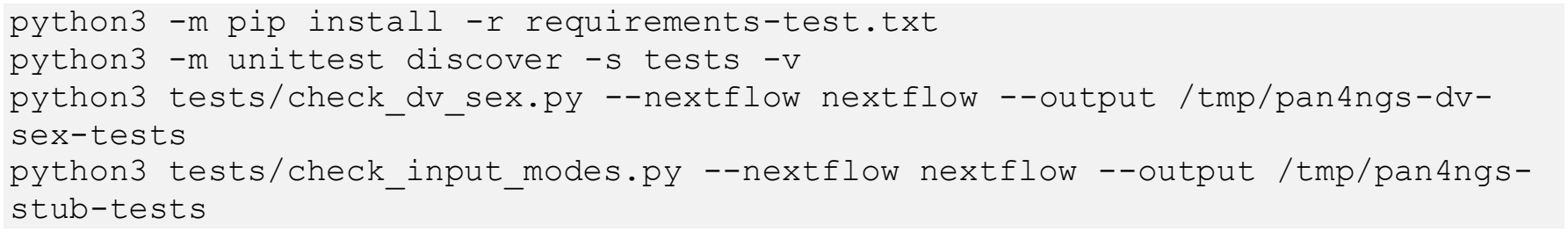

**▴ CRITICAL STEP** The tests use stub tasks to check input validation, workflow routing, sex-chromosome processing and VCF field retention. They do not run vg, DeepVariant or PanGenie on sequencing data. Benchmark a pilot sample in Step 24.

**? TROUBLESHOOTING**

### *Prepare the sample sheet* ● TIMING 10–30 min for a small cohort

**5** For FASTQ input, create samples.fastq.csv as shown below. Specify absolute paths to paired, gzip-compressed files. Use a unique sample identifier that starts with a letter or digit and contains only letters, digits, underscores, hyphens or periods. Set sex to auto to infer the ploidy setting in Step 13. To specify the setting directly, enter male or female. Use the same header and identifier rules for alignment input (Step 6).

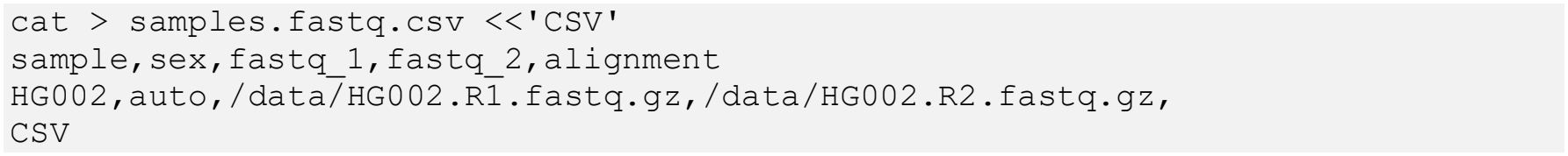

**6** For multiple lanes, separate paths within each FASTQ column with semicolons. List the lanes in the same order for R1 and R2. For alignment input, create samples.bam_cram.csv, leave both FASTQ columns empty and specify one BAM or CRAM file per row. A sheet can contain both BAM and CRAM files. Process FASTQ

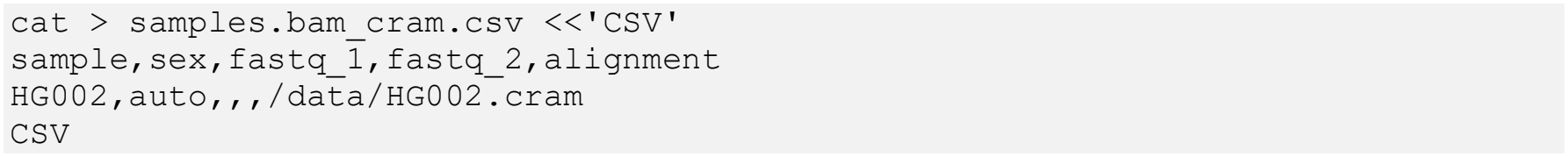

**? TROUBLESHOOTING**

**7** Verify that the compute nodes can read every file. Test compressed FASTQ files with gzip -t and check that mates have the same read count and order. Check BAM or CRAM integrity with samtools quickcheck. Archive the sample sheet and its checksum.

**▪ PAUSE POINT** Save the validated sample sheets and configuration files. If paths or resources change before launch, repeat the relevant checks.

### *Call SNVs and indels* ● TIMING 14–16 CPU h for Steps 8–11 and approximately 450 CPU h for Steps 12–15, per genome

**8** For FASTQ input, launch the small-variant branch with the slurm profile. For BAM or CRAM input, go to Step 9. Submit from a host that can access Slurm and keep the Nextflow session active until the run finishes. Add -c site.config if the cluster requires a site configuration. The command explicitly sets the default resource requests. After launch, proceed to Step 10.

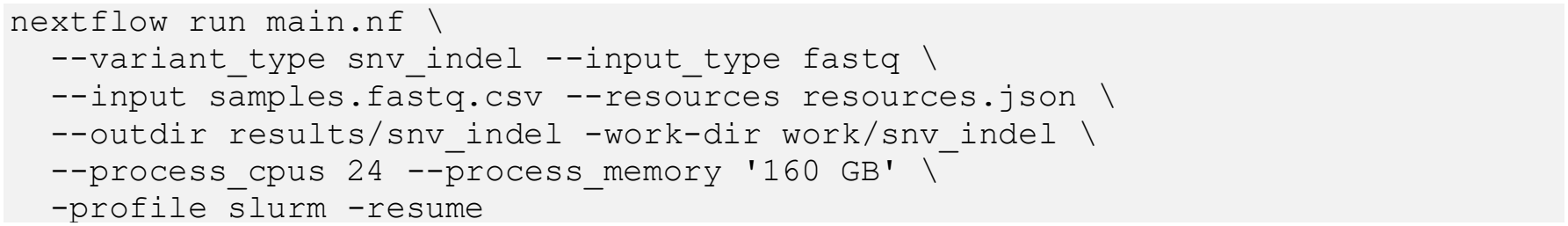

**? TROUBLESHOOTING**

**9** For BAM or CRAM input, use the sample sheet from Step 6 and set --input_type bam_cram. For CRAM files, verify input_cram_ref. The example uses the local profile on a single server. Replace -profile local with -profile slurm to use a cluster.

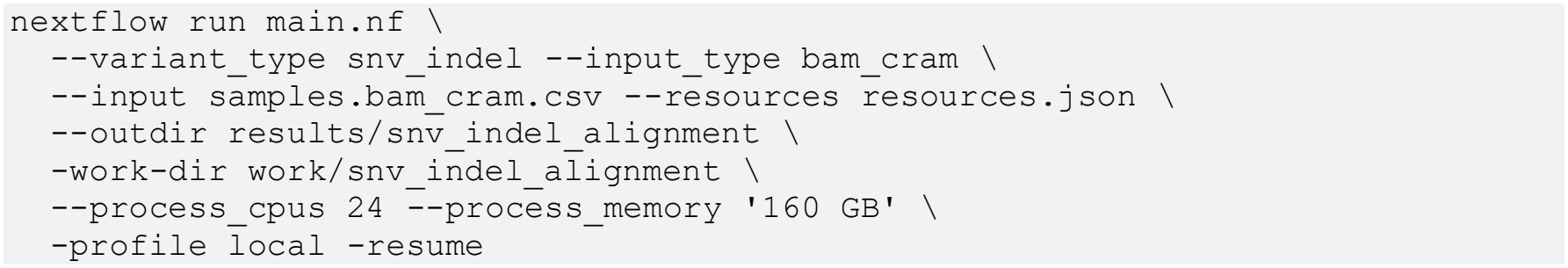

**? TROUBLESHOOTING**

**10** Inspect 110.fastq_prep/<SAMPLE>/ for FASTQ input or 111.cram_prep/<SAMPLE>/ for alignment input. For BAM and CRAM files, the workflow first groups records by read name and extracts paired reads. It combines lanes and splits the reads into compressed, paired chunks. The published FASTQ files are symbolic links. Keep their targets in the work directory.

**11** Check the k-mer counts in 120.kmc/<SAMPLE>_kmc.kff and the personalized graph in 130.haplotype/<SAMPLE>.gbz. KMC counts 29-mers in the combined reads. The command vg haplotypes uses --include-reference and --diploid-sampling with the remaining sampling parameters at their defaults. The INDEX process runs vg index -j and vg minimizer. Check that the .gbz, .dist and .min files for this sample and the .kff file are nonempty.

**▴ CRITICAL STEP** Use the distance and minimizer indexes generated from the same sample-specific graph. Indexes from the full graph or from another sample are incompatible.

**? TROUBLESHOOTING**

**12** Inspect the graph alignments in 140.giraffe/ and the projected alignments in 150.surject/. MAP aligns the read chunks with vg giraffe and concatenates the GAM files. SURJECT projects these alignments onto the CHM13v2 paths with vg surject and sorts the BAM file. Use samtools flagstat to check the mapping rate. Compare the contig names in the BAM header with the configured chromosome list.

**▴ CRITICAL STEP** Record the instrument used to generate the reads separately. The projection step writes PL:MGI to every read group, irrespective of the sequencing platform.

**? TROUBLESHOOTING**

**13** Review 155.sex_detect/<SAMPLE>.sex and the accompanying <SAMPLE>.sex.json. With sex set to auto, the workflow divides the number of reads mapped to chrY by the number mapped to chrX and rounds the ratio to three decimal places. A ratio >0.02 selects male. A ratio ≤0.02 selects female. Inference stops if a count is unavailable or no reads map to chrX. A value of male or female in the sample sheet overrides the inferred setting. Check the counts and the inferred and applied settings in the JSON file.

**▴ CRITICAL STEP** The applied setting controls ploidy and inclusion of chrY in Step 15. Review samples with low coverage, discordant metadata or a ratio near 0.02. The ratio alone cannot establish a karyotype.

**? TROUBLESHOOTING**

**14** Inspect the realigned BAM files in 170.abra2/. SPLIT_LEFT extracts reads by chromosome and left-aligns indels with bamleftalign. The ABRA2 process identifies targets with GATK3 RealignerTargetCreator, extends them by 160 bp using BEDTools and realigns reads with ABRA2. Intermediate files remain in the work directory. This branch skips duplicate marking and stops if an expected chromosome has no mapped reads.

**? TROUBLESHOOTING**

**15** Inspect 180.dv_autosomes/ for autosomes and chrM, 181.dv_sex_chr/ for sex chromosomes and 182.dv_post_process/ for the final VCF. DeepVariant uses the WGS model with ref_clean to generate an indexed VCF and gVCF for each chromosome. With the male setting, --haploid_contigs and --par_regions_bed specify haploid calling on chrX and chrY outside the PARs. With the female setting, the workflow calls chrX as diploid and omits chrY.

Compare the expected and observed chromosomes in <SAMPLE>.completeness.json. POSTPROCESS rejects missing, empty or duplicate chromosome VCFs and concatenates the files with bcftools concat -a.

**▴ CRITICAL STEP** Use

<SAMPLE>.WGS.final.vcf.gz for downstream analysis. Concatenation retains the DeepVariant genotypes and likelihoods. DeepVariant encodes haploid calls outside the PARs as homozygous genotypes (for example, 1/1). Convert these records in a separate file only if downstream software requires single-allele notation. Preserve diploid genotypes within the PARs.

**? TROUBLESHOOTING**

### *Genotype panel variants with PanGenie* ● TIMING Approximately 35 CPU h per 30× genome

**16** Launch the SV genotyping branch separately with --variant_type sv. Choose option A for FASTQ files or option B for BAM or CRAM files. This run repeats read preparation, k-mer counting and haplotype sampling (Steps 10 and 11), then constructs a phased panel and genotypes it directly from the reads. It skips the mapping indexes and alignment steps.

**(A)** *FASTQ input.* Use the slurm profile on a cluster or substitute -profile local on a single server.

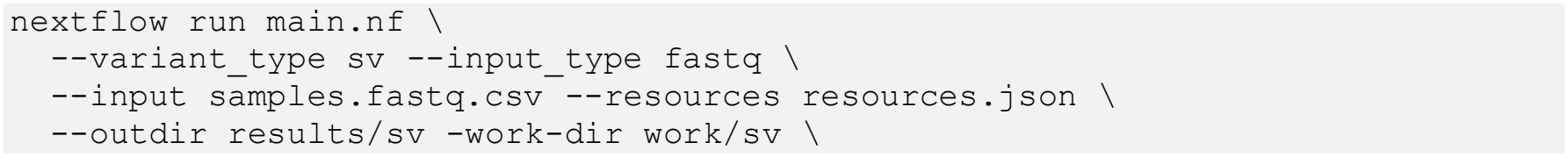
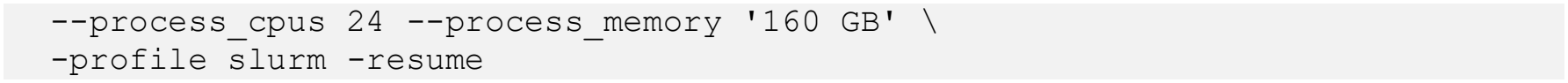

**(B)** *BAM or CRAM input.* Use the alignment sample sheet from Step 6. For CRAM files, use the decoding reference specified in Step 2.

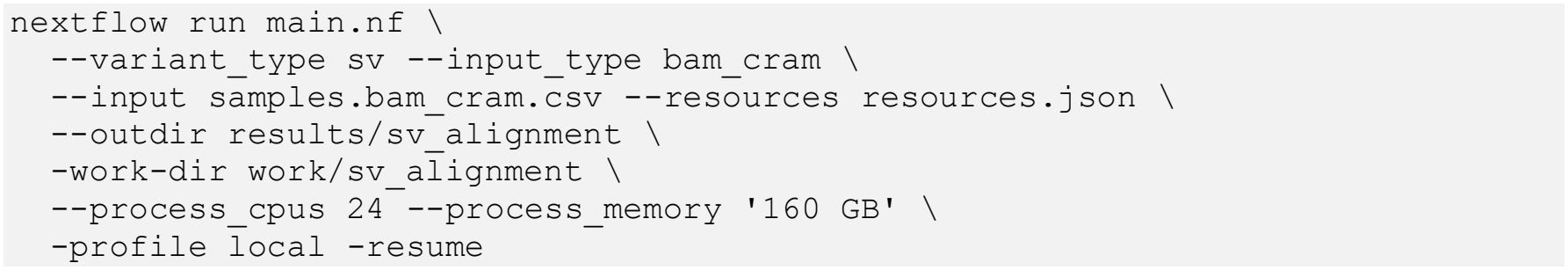

**? TROUBLESHOOTING**

**17** Inspect the indexed graph VCF (<SAMPLE>.gbz.vcf.gz), filtered panel (<SAMPLE>.pangenie_input.vcf) and report (<SAMPLE>.panel.json) in 200.vg_genotype/. DECONSTRUCT runs vg deconstruct -L 0.75 against the reference paths. It retains the configured chromosomes, filters out records with >20% missing genotypes and removes the sample named by exclude_graph_sample. It then discards sites without alternate alleles and trims unused alternate alleles. The task stops if records overlap, are unsorted, contain symbolic alleles or lack phased diploid genotypes.

**? TROUBLESHOOTING**

**18** Check the sample list and per-contig record counts in <SAMPLE>.panel.json. Verify that the excluded sample is absent.

**? TROUBLESHOOTING**

**19** Inspect the PanGenie logs and check that 210.pangenie/<SAMPLE>_genotyping.vcf contains variant records. PanGenie-index processes the panel and the reference. PanGenie reads both decompressed FASTQ files through a named pipe. Failure during decompression or genotyping stops the task.

**? TROUBLESHOOTING**

**20** Retain the original PanGenie VCF. It includes SNVs, indels and SVs and can contain multiallelic sites. Before extracting SVs, specify the size range and how to handle multiallelic records and missing genotypes. Save normalized, filtered or compressed files under new names.

**▴ CRITICAL STEP** PanGenie reports diploid panel genotypes. The panel report flags chrX, chrY and chrM, for which we have not validated this genotype model. Restrict the example SV benchmark to autosomes.

**▪ PAUSE POINT** Keep the launch directory, .nextflow cache and work directory to resume a run with -resume. Before cleaning up, copy any results that still point to files in the work directory.

### Optional germline and tumor-only analyses

For germline SV discovery, copy examples/resources.discovery.json to resources.discovery.json and set the paths to the matching graph, CHM13v2 FASTA and tools. Run preflight as in Step 2 with the selected resource file and variant type. Use separate work and output directories for each run.

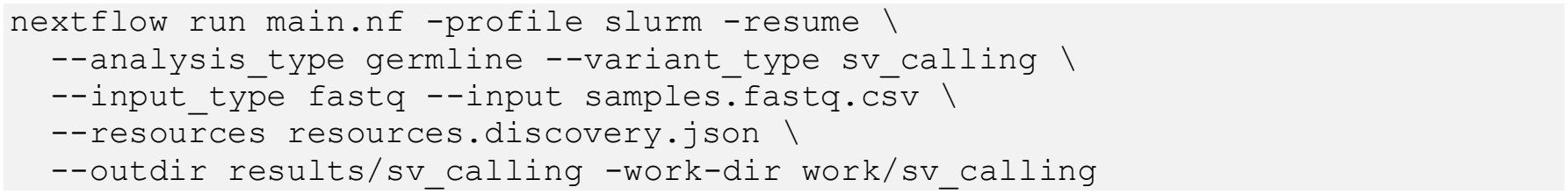

Replace sv_calling with cnv for CNVnator, str for ExpansionHunter or discovery for all three analyses. Specify the autosomes and depth bin size for CNVnator. Supply a CHM13v2 repeat catalog and its metadata for ExpansionHunter.

For tumor-only analysis, configure examples/resources.somatic.json and save it as resources.somatic.json. In pairs.csv, use the header pair,tumor,normal and leave normal empty. Match each tumor identifier to the sample sheet. Add --analysis-type somatic to preflight. Use snv_indel for Mutect2 or sv for Manta.

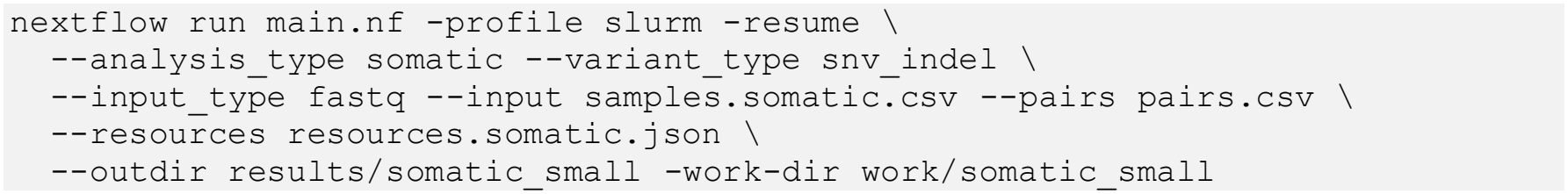

### Check outputs and archive records ● TIMING 30 min per run

**21** Check the output directory for each branch that you ran. For small variants, verify 182.dv_post_process/<SAMPLE>.WGS.final.vcf.gz, its .tbi index and <SAMPLE>.completeness.json. For panel genotypes, verify 210.pangenie/<SAMPLE>_genotyping.vcf. These relative paths apply to all input formats.

For Manta, check diploidSV.vcf.gz for germline calls or tumorSV.vcf.gz for tumor-only candidates. For CNVnator, inspect the calls table and ROOT file. For ExpansionHunter, check the VCF and JSON files. For Mutect2, check chromosome_status.json and retain the full filtered VCF to apply the Fig. 4 selection.

**22** Archive the sample sheet, resources.json, the branch-specific resource lock, the site configuration, the launch command and the commit identifier. Retain the trace, report, timeline and workflow diagram in pipeline_info/ and the Slurm accounting records, if applicable. Report measured CPU time and peak memory separately from requested resources. Before a repeat run, verify the resources against the original lock. The following example checks the small-variant branch.

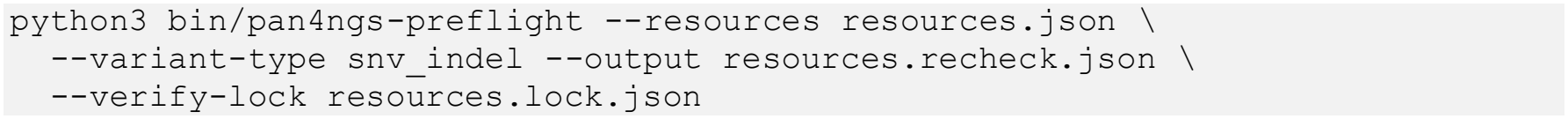

**23** Use the per-sample VCFs as the primary outputs. Validate any subsequent aggregation of gVCFs with GLnexus^35^ or merging of PanGenie calls. A site absent from a sample-specific panel has no genotype for that sample. Coding it as homozygous reference can bias cohort allele frequencies.

### *Benchmark a representative sample* ● TIMING 40–55 min per call set for Step 24A

**24** Match the sample, assembly and evaluation regions to the benchmark. Archive the commands and the counts of true positives, false positives and false negatives. Use option A for small variants, option B for panel-based SV genotyping and option C for comparisons with CNV callers.

**(A)** SNVs and indels

i. Download the indexed GIAB v5.0q small-variant VCF and benchmark BED for HG002 on CHM13v2. Prepare chrom24.list with one chromosome per line (chr1–chr22, chrX and chrY). The loop below extracts the corresponding BED intervals.
ii. Run hap.py with the vcfeval engine for each chromosome. Use --pass-only and, for HG002, --gender male. Supply the indexed reference FASTA used for calling.

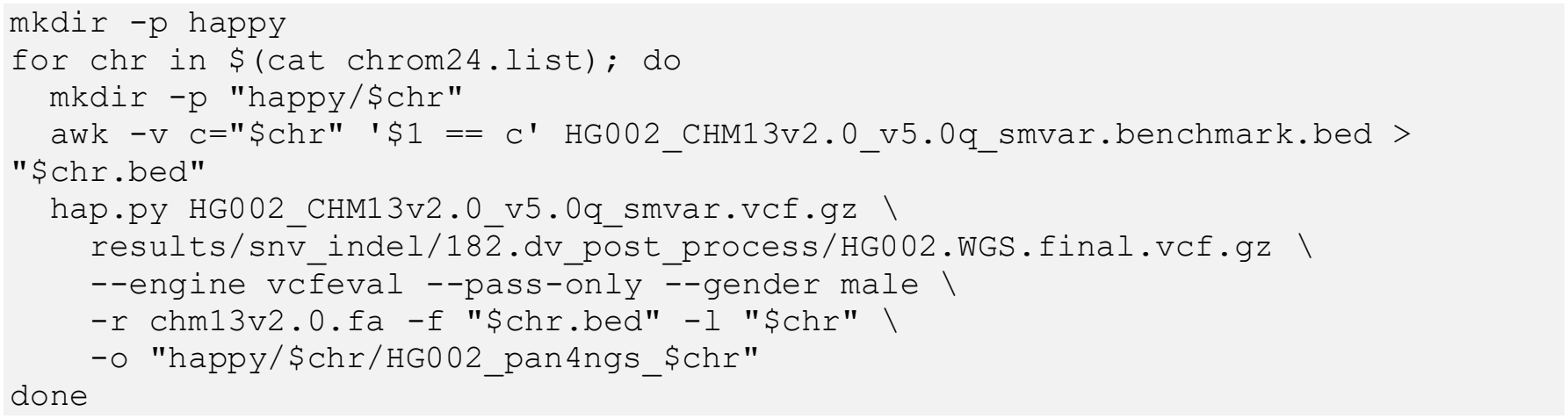

(iii) For each chromosome and variant type (SNP or INDEL), select the single overall PASS row from the hap.py summary. If using *.extended.csv, select the aggregate row across subsets, subtypes and genotypes. Sum TRUTH.TP, TRUTH.FN, QUERY.TP and QUERY.FP across chromosomes for each type. Calculate precision, recall and F1 from these totals (see Anticipated results).
(iv) Apply the same command, truth set and benchmark regions to each comparator VCF. Inspect the results by chromosome and indel size (Fig. 2d–f).

**(B)** Panel-based SV genotyping

i. Compress and index the PanGenie VCF, split multiallelic records with bcftools norm and index the resulting VCF. Prepare chrom22.list with one autosome per line (chr1–chr22).

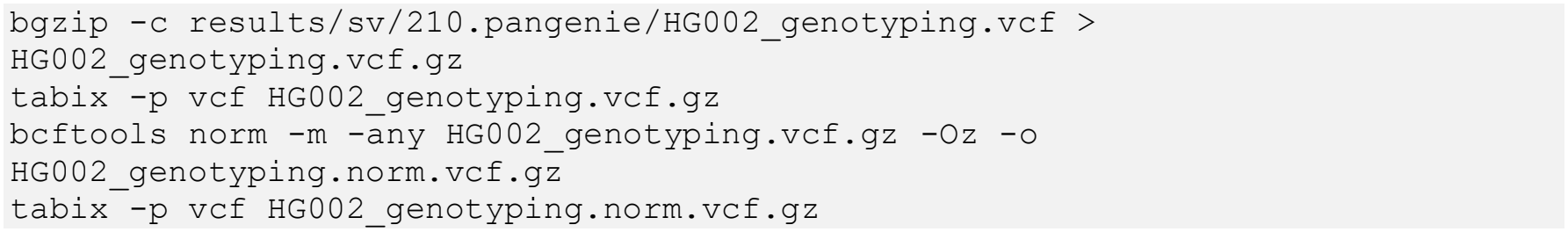

(ii) Use Truvari^34^ v4.3.1 with the GIAB v5.0q SV benchmark for CHM13v2. This example evaluates the CHM13v2 calls directly. For the comparison in Fig. 3a, we instead lifted the calls over to GRCh38 with pyliftover and used the GRCh38 benchmark with the same Truvari settings (see Experimental design). The example sets a minimum benchmark size of 50 bp (-s 50), a minimum query size of 15 bp (-S 15) and a maximum size of 100 kb. It allows a breakpoint distance of 1,000 bp and requires size similarity ≥0.3, with no minimum sequence similarity or reciprocal overlap. The --no-ref c option excludes homozygous reference and missing query genotypes. The --pick multi option allows multiple matches. Calculate event-level precision, recall and F1 for each run.

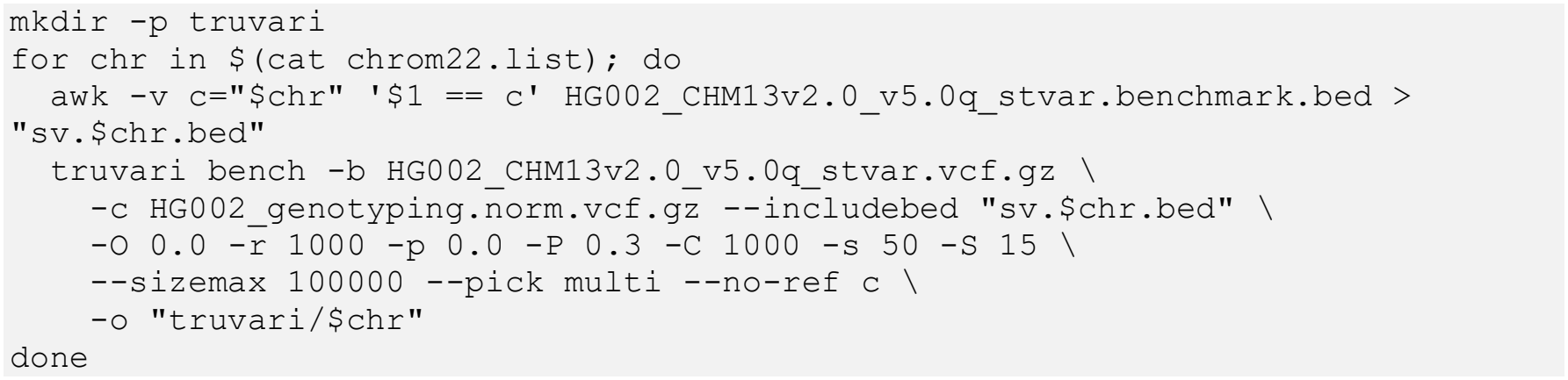

**(C)** *Comparisons with CNV callers.* Specify the truth set, minimum event length, overlap criterion and rules for matching copy number gains to duplications or insertions. In our comparison, we restricted events to 10 kb–10 Mb and required a reciprocal overlap of at least 50% (see Experimental design). Evaluate all events together, then deletions and the combined group of duplications and insertions separately. Report event recovery separately from copy number estimation.

**? TROUBLESHOOTING**

## Timing

Steps 1–4, installation and resource checks, 1–2 h of hands-on time per release, excluding downloads

Steps 5–7, sample sheet preparation, 10–30 min for a small cohort

Steps 8–11, read preparation, k-mer counting and haplotype sampling, 3–4 h elapsed (14–16 CPU h) per sample

Steps 12–15, mapping, projection, realignment and calling, approximately 450 CPU h per genome

Steps 16–20, SV genotyping from FASTQ to VCF, approximately 35 CPU h per 30× genome, including 14–16 CPU h for the initial steps common to both branches Steps 21–23, output checks and archiving, approximately 30 min per run

Step 24A, small-variant benchmarking with hap.py, 40–55 min per call set for 24 chromosomes processed sequentially

We measured the computing times for Steps 8–20 (Table 2) and Step 24A. Times for Steps 1–7 and 21–23 are estimates of hands-on work. Timings for Steps 24B and 24C were not recorded. Concurrency, resource limits and queue times affect elapsed time. To estimate elapsed time for a cohort, use the trace and timeline of a pilot run. For Fig. 4, Manta calling alone used 60.70 CPU h with Pan4NGS alignments and 49.02 CPU h with BWA-MEM alignments, excluding mapping and benchmarking.

## Troubleshooting

Table 3 lists common problems, their causes and corrective actions. For Mutect2, check whether a missing chromosome was skipped because it had no mapped reads. For repeat genotyping, verify the catalog coordinates and reference checksum.

## Anticipated results

### Output files

The small-variant branch produces an indexed whole-genome VCF in CHM13v2 coordinates, per-chromosome VCFs and gVCFs, and realigned BAM files. For HG002 at 30× coverage, the final VCF contained 4.60 million PASS records, 2.41 million RefCall records and 0.42 million NoCall records. Only PASS records contributed to the small-variant accuracy estimates.

The SV genotyping branch produces a PanGenie VCF with genotypes for variants in the sample-specific panel. Panel composition can differ among samples. Use the panel report to distinguish a site excluded from the panel from a site with a missing genotype.

### Small-variant accuracy

At 30× coverage of HG002, Pan4NGS achieved 99.62% precision and 98.80% recall for SNVs and 97.70% precision and 94.91% recall for indels. The corresponding F1 scores were 99.21% and 96.28%, compared with 98.94% and 95.68% for BWA-MEM with DeepVariant and 97.85% and 92.88% for BWA-MEM with GATK HaplotypeCaller (Fig. 2a,b and Table 1).

Pan4NGS yielded 53,311 SNV errors and 60,495 indel errors, counting false positives and false negatives together (Fig. 2c). The corresponding counts were 71,288 and 69,737 with BWA-MEM and DeepVariant and 143,780 and 113,757 with BWA-MEM and GATK HaplotypeCaller. Fewer false negatives accounted for most of the reduction in SNV errors relative to BWA-MEM with DeepVariant (40,565 versus 53,844).

F1 scores increased with coverage for all three workflows. For Pan4NGS, increasing coverage from 30× to 40× raised the SNV F1 score by 0.03 percentage points and the indel F1 score by 0.53 percentage points. At 20×, Pan4NGS had a higher SNV F1 score than BWA-MEM with DeepVariant (98.80% versus 98.67%) and a lower indel F1 score (93.48% versus 93.84%).

At 30×, Pan4NGS had the highest F1 score for deletions in all three size classes and for insertions up to 15 bp (Fig. 2d). For deletions ≥16 bp, the F1 score was 85.4% with Pan4NGS and 82.5% with BWA-MEM and DeepVariant. For insertions of 6–15 bp, the corresponding scores were 89.5% and 87.4%. For insertions ≥16 bp, GATK HaplotypeCaller had the highest F1 score (78.5%), followed by Pan4NGS (77.1%) and BWA-MEM with DeepVariant (69.8%).

Across the autosomes and chrX, Pan4NGS had the highest indel F1 score on each chromosome and the highest SNV F1 score on all except chr21 (Fig. 2e,f). On chr21, the SNV F1 score was 0.03 percentage points lower than that of BWA-MEM with DeepVariant. Autosomal SNV F1 scores for Pan4NGS ranged from 97.69% to 99.54%, with the lowest values on chr15, chr16 and chr19.

### Sex-chromosome calls

The largest differences occurred on chrX. At 30×, SNV and indel F1 scores were 98.80% and 96.08% for Pan4NGS, 96.96% and 91.15% for BWA-MEM with DeepVariant and 92.82% and 89.16% for BWA-MEM with GATK HaplotypeCaller (Fig. 2e,f). The two linear workflows treated chrX as diploid and yielded 835 and 1,942 SNV genotype errors, respectively. Pan4NGS used a haploid model outside the PARs and yielded no SNV genotype errors in the evaluated chrX regions. The chrX results therefore reflect differences in both ploidy settings and read processing.

We evaluated the genotypes as written by DeepVariant. The benchmark regions excluded the PARs. On chrY, the benchmark contained only 119 SNVs and 234 indels. Across the three coverage levels, no workflow recovered more than two SNVs or approximately one-quarter of the indels. These data provide little basis for comparing workflows on chrY.

### Structural variant genotyping

Across three BGI-T7 sequencing runs of HG002 at approximately 30×, PanGenie with the CPC2 core panel achieved a mean precision of 87.4%, a mean recall of 65.4% and a mean F1 score of 74.8% (Fig. 3a). We obtained these values after lifting the CHM13v2 calls over to GRCh38 and comparing them with the GIAB v5.0q SV benchmark for GRCh38. They describe event detection under the Truvari^34^ matching criteria in Step 24B. They do not measure exact genotype concordance. In a separate PCR-free NovaSeq data set, precision was 88.2%, recall was 67.2% and the F1 score was 76.2%.

GraphTyper2 with YangLab 1KCP had a mean precision of 55.1%, a mean recall of 52.2% and a mean F1 score of 53.6%. GraphTyper2 used ten BGI-T7 runs, and PanGenie used three other runs. Because the panels, reference assemblies and sequencing runs varied across comparisons and the PanGenie calls required liftover, these results do not isolate the contribution of the caller or the panel.

For one 30× genome, Pan4NGS with the CPC2 core panel used 35 CPU h and a peak of 120 GB of memory from FASTQ to the PanGenie VCF. GraphTyper2 with YangLab 1KCP used 56 CPU h and 135 GB (Fig. 3b).

### Recovery of deletions, duplications and insertions

In the separate CNV comparison, the F1 score across all events was 57.4% for PanGenie with the CPC2 core panel, 27.6% for DRAGEN CNV, 19.5–22.3% for CNVpytor and 5.9–6.1% for DELLY (Fig. 3c). PanGenie had lower precision (69.2% versus 75.0–92.5%) and higher recall (48.9% versus 2.3–15.8%) than the other callers.

For deletions, PanGenie and DRAGEN CNV had similar F1 scores (61.2% and 60.3%, respectively, Fig. 3d). For duplications and insertions combined, PanGenie recovered 43.3% of benchmark events at 73.9% precision. Recall for the other callers was ≤0.4% (Fig. 3e).

These comparisons concern event detection. A diploid panel genotype does not specify absolute copy number.

### Germline SV calling and STR detection

At 30× coverage, Manta had higher recall with Pan4NGS than with BWA-MEM (21.75% versus 18.65%) but lower precision (93.63% versus 95.48%). The corresponding F1 scores were 35.30% and 31.20% (Fig. 3f). For detection of non-reference STR lengths, ExpansionHunter achieved F1 scores of 89.50% with Pan4NGS and 88.98% with BWA-MEM (Fig. 3g). This endpoint measures whether a locus carries a non-reference allele, irrespective of exact genotype concordance.

### Somatic variant detection across allele fractions

In the 500× HapMap Mixture, overall recall was slightly lower with Pan4NGS than with BWA-MEM for SNVs (70.37% versus 70.68%) and indels (16.96% versus 17.34%) (Fig. 4a,b). Among 12,429 SVs with concordant VAFs, Manta recovered 1,964 (15.80%) with Pan4NGS and 1,707 (13.73%) with BWA-MEM (Fig. 4c). The net gain of 257 events comprised 276 more insertions and 19 fewer deletions.

### Quality control

Check the observed chromosomes in <SAMPLE>.completeness.json against the expected set. Compare the applied ploidy setting in <SAMPLE>.sex.json with the sample metadata, particularly when the chrY-to-chrX read ratio is close to 0.02. If recall is unexpectedly low across chromosomes, check the sample identity, assembly, contig names and benchmark intervals before interpreting differences in accuracy (Table 3).

### Calculation of performance metrics

For small variants, hap.py and vcfeval count true positives separately in the truth and query call sets because equivalent alleles can have different VCF representations.^27,33^ Calculate recall as TRUTH.TP / (TRUTH.TP + TRUTH.FN) and precision as QUERY.TP / (QUERY.TP + QUERY.FP). Calls outside the benchmark regions are classified as unknown and excluded. Calculate F1 as 2 × precision × recall / (precision + recall). The hap.py categories SNP and INDEL correspond here to SNVs and indels, respectively. The latter category includes complex alleles.

For the SV genotyping comparison in Fig. 3a, report results across the evaluated autosomes for each sequencing run. Calculate precision, recall and F1 for each run, then average each metric across runs. The mean of the individual F1 scores can differ from the F1 score calculated from mean precision and mean recall. In Fig. 4a,b, unmatched calls were not independently adjudicated. The precision and F1 proxies therefore describe benchmark matching and should not be interpreted as estimates of precision and F1.

## Data availability

The HG002 NovaSeq data^23^ are available through the Registry of Open Data on AWS (https://registry.opendata.aws/google-brain-genomics-public/). The GIAB HG002 v5.0q release^24^ includes the small-variant and SV benchmarks for CHM13v2 and GRCh38 and their evaluation regions (https://ftp-trace.ncbi.nlm.nih.gov/ReferenceSamples/giab/release/AshkenazimTrio/HG002_NA24385_son/v5.0q/). The T2T-CHM13v2.0 reference is available at https://github.com/marbl/CHM13. The CPC data portal (https://pog.fudan.edu.cn/cpc/#/data) lists the CPC2–HPRC2 and CPC2 core graphs under phase II. Sign in and request access to view the phase II downloads. The 1KCP resources^20^ are available at the 1KCP data portal (https://yanglab.westlake.edu.cn/1kcp). The HG002 BGI-T7 WGS data were generated at Fuwai Hospital, Chinese Academy of Medical Sciences, and are not available for distribution. The metrics for each of these runs are provided with the Source Data. Source Data for Figs. 2 and 3 contain the underlying counts and metrics. The HG002 STR genotypes used in Fig. 3g are available from the Broad Institute (https://github.com/broadinstitute/str-truth-set-v2). The SMaHT HapMap Mixture benchmark (v1.0.0) is available at https://doi.org/10.5281/zenodo.17544617.

## Code availability

Pan4NGS v0.3.0 is distributed under the MIT license at https://github.com/Shuhua-Group/Pan4NGS. The revision used in this protocol (release v0.3.0, commit 9d2448e3cf41ffbe021bf860ca0462ce5ad0e741) is archived at Zenodo (https://doi.org/10.5281/zenodo.25198909).

## Acknowledgements

We thank Dr. Xinjiang Tan for developing the initial version of Pan4NGS, which has been publicly available on GitHub since 31 July 2023 (https://github.com/Shuhua-Group/CPC-graph-based-NGS-pipeline). That earlier version has been applied in the Chinese Pangenome Consortium’s phase1 data analysis (Gao et al., Nature 2023). We also thank our colleagues at MGI Tech and BGI Genomics for valuable discussions on potential improvements to this early version and how its design could inform subsequent developments. This study was supported by the Shanghai Science and Technology Commission Program (25JS2810100), the Fundamental and Interdisciplinary Disciplines Breakthrough Plan of the Ministry of Education of China (JYB2025XDXM508), the Shenzhen Medical Research Fund (C2503001), the National Natural Science Foundation of China (NSFC) grants (32288101, 32470649, 32300499, 32270665, 32300495), Fund of Fudan University and Cao’ejiang Basic Research (24FCB08), and the National Key Research and Development Program of China (No. 2023YFC2605400). The CFFF Computing Platform of Fudan University supported the computational work in this study.

## Author contributions

S.X. conceived the study. Y.L. and S.X. supervised the project. Y.C., X. T., Z.Y., S.L. and W.Z. designed the workflow. Y.C., X. T., Z.Y., S.L. and W.Z. implemented and tested the workflow and performed the benchmarks. Y.C. and X. Tang wrote the manuscript. All authors reviewed and approved the final manuscript.

## Key references

1. Yang Gao^#^, Xiaofei Yang^#^, Hao Chen^#^, Xinjiang Tan^#^, Zhaoqing Yang^#^, Lian Deng^#^, Baonan Wang, Shuang Kong, Songyang Li, Yuhang Cui, Chang Lei, Yimin Wang, Yuwen Pan, Sen Ma, Hao Sun, Xiaohan Zhao, Yingbing Shi, Ziyi Yang, Dongdong Wu, Shaoyuan Wu, Xingming Zhao, Binyin Shi, Li Jin, Zhibin Hu, Chinese Pangenome Consortium (CPC), Yan Lu*, Jiayou Chu*, Kai Ye*, Shuhua Xu*. A Pangenome Reference of 36 Chinese populations. ***Nature***. 2023. 619:112-121.
2. Chinese Pangenome Consortium. Chinese Pangenome Reference 2.0. under review.

